# Silencing of the DEC2 Transcriptional Program in Muscle Decreases Sleep Need

**DOI:** 10.64898/2026.12.07.772001

**Authors:** Daniel C. Levine, Mingyang Ma, Victor van Alebeek, John M. Webb, Louis J. Ptáček, Ying-Hui Fu

## Abstract

Humans require 7-9 hours of sleep each night to awaken refreshed, yet the mechanisms that dictate the daily duration of sleep remain incompletely understood. Our lab previously identified a heritable missense mutation in the transcription factor, *DEC2*, that decreases sleep duration each night relative to non-mutation carriers in the same family (1). While expressing the full-length mutant gene in mouse models decreased sleep and increased activation of wake-promoting pathways in the hypothalamus (1, 2), a gap remained in our understanding of the molecular mechanism whereby this mutation affected sleep duration. Here, we find that the mutation that causes short sleep duration in humans falls within a conserved intragenic CpG island and exerts effects on sleep by silencing *DEC2* in muscles. Bisulfite sequencing of wild type and mutant alleles in BAC transgenic mice revealed alterations in DNA methylation within the mutation-containing CpG island and in nearby intragenic CpG sites that correlated with silencing of *DEC2* expression in heart, gastrocnemius, and soleus muscles. Muscle-specific viral knockdown of *mDec2* was sufficient to decrease daily sleep duration and improve recovery from sleep deprivation, recapitulating short-sleeping phenotypes of the mutant allele. Comparative transcriptomics of gastrocnemius tissue across short-sleeping mouse models uncovered a sleep-associated transcriptional program in muscle that involves expression of oxidative phosphorylation genes. Altogether, we find that intragenic DNA methylation of *DEC2* affects daily sleep duration and regulates expression of oxidative phosphorylation genes in muscle.

**Significance Statement:** A goal of modern research is to uncover the mechanisms that regulate sleep quality and duration to improve daily life and help prevent the development of myriad diseases. We leverage a powerful genetic model with improved sleep duration to identify a novel mechanism in sleep control that involves intragenic CpG island DNA methylation and control of an oxidative phosphorylation gene program in the muscle. Muscle-specific interventions of this pathway are sufficient to decrease sleep duration, suggesting that future studies that focus on peripheral tissues like muscle may yield impactful new insights into the mechanisms that regulate sleep.

## Introduction

Sleep is a conserved daily feature of animal life and depriving an organism of sleep disrupts mood, cognitive function, and eventually, processes that are necessary for life. Most humans require 7-9 hours of sleep each day, yet rare genetic variation in Differentially Expressed in Chondrocytes 2 (*DEC2*, aka *BHLHE41*) reduces the need for sleep to just 6.5 hours per night in affected family members (1). Introducing this missense mutation (P384R) for familial natural short sleep (FNSS) into mice and *Drosophila* is sufficient to decrease both baseline sleep, and recovery sleep after sleep deprivation, suggesting this FNSS mutation improves the functional efficiency of sleep. Subsequent identification of a nearby missense mutation on *hDEC2* (Y362H) by Sanger sequencing of dizygotic twins with differential recovery from sleep deprivation (3) reinforces the importance of this gene in regulating human sleep, yet the mechanisms whereby *DEC2* regulates sleep remain incompletely understood. As the FNSS mutation improves healthspan in *Drosophila* (4) and neurodegenerative disorders associated with aging in mice (5), understanding the mechanisms whereby DEC2 regulates sleep is critical for promoting healthy aging.

DEC2 is a basic Helix-Loop-Helix (bHLH) transcription factor that binds at E-box elements on DNA and represses other members of this large transcription factor family such as Brain and Muscle Arnt-Like 1 (BMAL1, aka *ARNTL*) and Myocyte Differentiation Factor 1 (MyoD1) (2, 6). Although the proline to arginine mutation that causes FNSS is predicted to have a major impact on protein function, this amino acid substitution falls within a largely unstructured domain within DEC2 and has a modest impact on repressive activity *in vitro* (2, 3). Interestingly, the unstructured domain that encompasses the FNSS mutation is composed of a remarkably high content of alanine (52 residues over 140 amino acids), each codon of which contains a CpG DNA-methylation element. Indeed, the DNA sequence immediately surrounding the FNSS mutation has been annotated with an intragenic CpG island (**Fig. 1A**). Intragenic CpG islands are rare and regulate tissue-specific gene expression patterns and isoform usage by transcriptional interference (7, 8). Thus, we hypothesized that the FNSS mutation regulates sleep by altering CpG island methylation and tissue-specific gene expression patterns of *hDEC2*.

**Figure 1:**
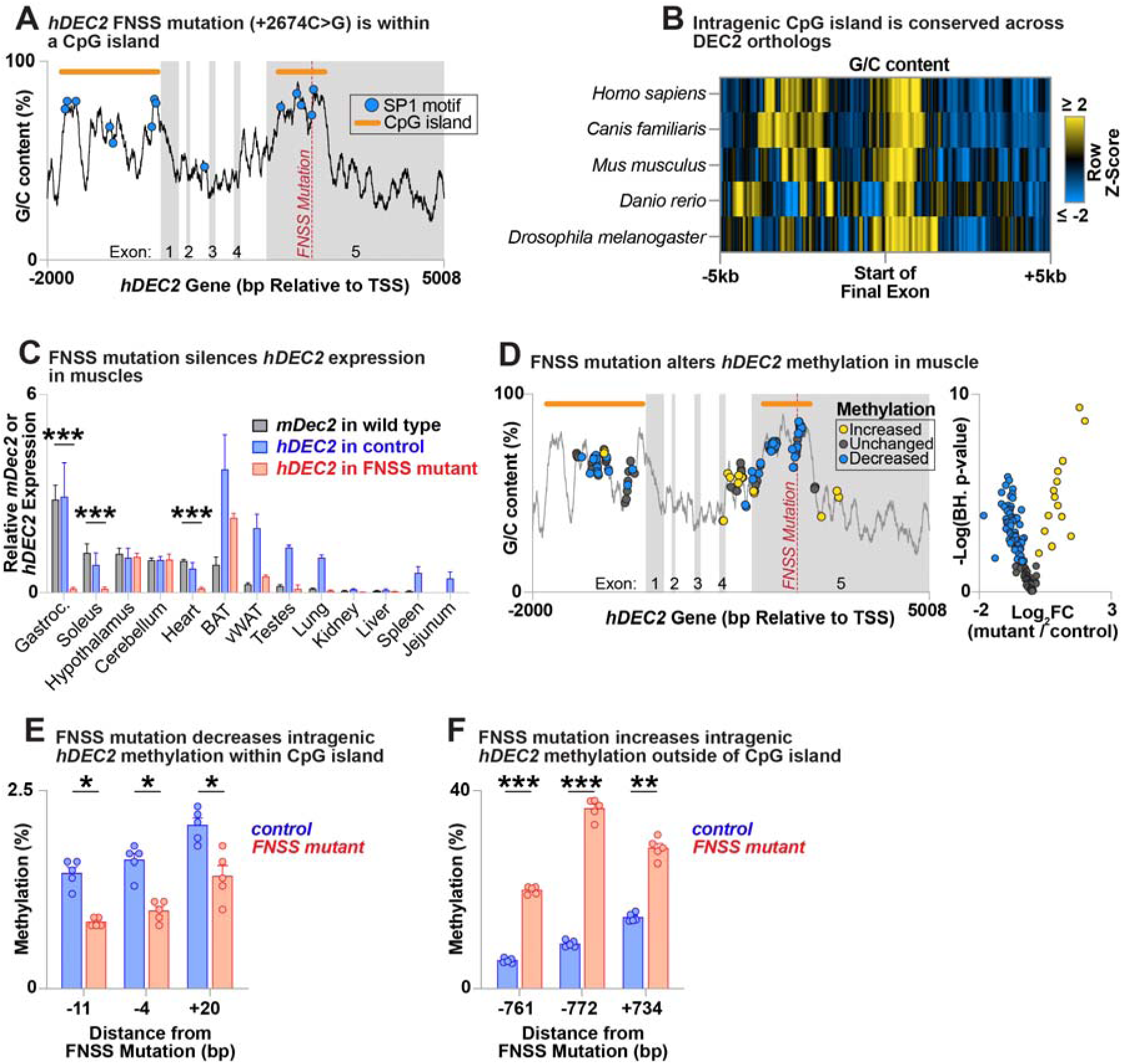
The FNSS mutation alters methylation of a conserved CpG island and silences *hDEC2* in muscle. **A)** GC content on a 100-nt rolling average for the *hDEC2* gene and promoter. Locations of the FNSS mutation (vertical line, +2674C>G), SP1 motifs (blue circles), and intragenic and promoter CpG islands (orange bars)) are annotated relative to the transcription start site (TSS). **B)** Z-score transformed, 100nt-rolling average GC content from DEC2 orthologues across the listed organisms. **C)** Expression of *mDec2* in wild type (black), *hDEC2* in control (blue) and *hDEC2* in FNSS mutant (red) across 13 tissues and normalized relative to expression of the gene in cerebellum from the same mouse (n=3 mice/group). Asterisks on Gastrocnemius, soleus, and heart indicate those tissues where *hDEC2* expression in FNSS mutant mice is significantly (adj.-p<0.0001) different from *mDec2* expression in wild type mice and where *hDEC2* expression in control mice is not changed in the same direction relative to *mDec2* expression in wild type mice. 2-way ANOVA with Šídák multiple comparisons. **D-F)** Bisulfite-PCR with deep sequencing of 11 amplicons encompassing 123 CpG DNA methylation sites across the *hDEC2* gene from control and FNSS mutant mice. **D)** Summary results in genic context and in volcano plot, and those CpG DNA methylation events detected **E)** within the intragenic CpG island and on **F)** nearby DNA outside of the intragenic CpG island. Benjamini-Hochberg corrected multiple t-testing (n=5 mice/group). * p<0.05, ** p<0.005, ***p<0.001. Mean +/- SEM. See also Supplemental Table 1 and Supplemental Figure 1.

Here, we find that the FNSS mutation silences expression of *hDEC2* specifically in the muscle by altering methylation of a conserved intragenic CpG island in *hDEC2*. AAV-mediated silencing of *mDec2* specifically in muscles is sufficient to recapitulate the phenotypes of the FNSS mutation by decreasing basal sleep, improving the efficiency of recovery sleep after sleep deprivation, and disrupting genome-wide expression of genes associated with oxidative phosphorylation and insomnia in muscle. Altogether, we find that the need for sleep is driven by transcriptional dysregulation of an oxidative metabolism program in muscle.

## Results

### The FNSS mutation alters methylation of a conserved CpG island and silences hDEC2 in muscle

We observed that the FNSS mutation in *hDEC2* maps to an ∼200 bp region at the start of the terminal exon where the rolling G/C content reaches ∼80% and there are numerous SP1 DNA-binding motifs, suggesting the presence of an intragenic CpG island (**Fig. 1A**). Indeed, this region of *hDEC2* is annotated as an intragenic CpG island according to the previously described method for vertebrate genomes (9), constituting one of three CpG islands annotated to the gene (including one in the promoter and another 5kb downstream that is not plotted) (**Fig. 1A, orange bars**). As P384 of DEC2 is highly conserved evolutionarily (1) and terminates a polyalanine tract (Y362 terminates another), we assessed whether high G/C content at the beginning of the terminal exon of *DEC2* orthologs was similarly conserved. 100-nucleotide rolling average G/C content was remarkably high at the start of the terminal exon of *DEC2* orthologs in *Homo sapiens* (*BHLHE41*, Hg38), *Canis familiaris* (*Bhlhe41* canFam6), *Mus musculus* (*Bhlhe41* mm39), *Danio rerio* (*bhlhe41* danRer11), and *Drosophila melanogaster* (*cwo* dm6) suggesting conservation of this CpG island into invertebrates (**Fig. 1B**). In contrast, G/C content was not elevated at the start of the terminal exon of *DEC1* in human (*BHLHE40*, Hg38) and mouse (*Bhlhe40*, mm39), suggesting that *DEC1* and *DEC2* are regulated under evolutionarily divergent mechanisms, consistent with differences in their organism-wide gene expression profiles (10) (**Supplemental Fig. 1A**).

To assess the impact of the FNSS mutation on tissue-specific expression patterns, we used bacterial artificial chromosome (BAC, RP11-788E19) transgenic mice containing a 100-kb DNA fragment that encodes proximal and distal *cis* regulatory elements, and all 5 exons and 4 introns of wild type *hDEC2* (“control”) or FNSS mutant *hDEC2* (“FNSS mutant”) genes (1). We quantified expression of *hDEC2* and *mDec2* relative to actin across 13 tissues (gastrocnemius, soleus, hypothalamus, cerebellum, heart, suprascapular brown adipose tissue (BAT), inguinal white adipose tissue (vWAT), testies, lung, kidney, liver, spleen, and jejunum) in control mice using qPCR primers that detect the full-length coding isoform of *mDec2* or *hDEC2*. Consistent with published expression levels (10), skeletal muscle tissues (gastrocnemius and soleus) expressed the highest levels of *mDec2*, while intra-abdominal tissues (jejunum, liver, kidney, spleen) expressed the least *mDec2*. Brain (cerebellum, hypothalamus) expressed a moderate amount (**Supplemental Fig. 1B**). Similarly, *hDEC2* expression in control mice was found at high levels in skeletal muscle, low levels in intra-abdominal tissues, and moderate levels in the brain, confirming that the ∼100kb of DNA within the BAC transgene drive tissue-specific gene expression patterns that are substantially similar to endogenous *mDec2* (**Supplemental Fig. 1B**). Remarkably, the organism-wide expression profile of *hDEC2* was substantially different in FNSS mutant mice such that muscles were among the tissues that expressed the lowest levels of the gene rather than the highest (**Supplemental Fig. 1B**). Indeed, normalizing for expression levels in a moderately-expressed tissue (cerebellum) revealed remarkable silencing of *hDEC2* in gastrocnemius, soleus, and heart muscles of FNSS mutant mice relative to *hDEC2* and *mDec2* in control mice (**Fig. 1C**). Overall, these data show that the FNSS mutation silences expression of full-length *DEC2* in the muscle.

We next sought to understand the extent to which decreased expression of full-length *hDEC2* in muscle of FNSS mutant mice was associated with changes in DNA methylation of the conserved intragenic CpG island in *hDEC2*. We PCR-amplified bisulfite-treated DNA and performed deep sequencing of sub-cloned amplicon libraries to quantify DNA methylation at 123 CpG sites from 11 amplicons across *hDEC2* in gastrocnemius from control and FNSS mutant mice. Importantly, this method allowed robust quantification of CpG elements within the intragenic CpG island (including the region surrounding the FNSS mutation) which are frequently not included in unbiased whole genome bisulfite sequencing methods (**Supplemental Fig. 1C**). Sequencing depth across genotypes was similar for each amplicon, minimizing background noise (**Supplemental Fig. 1D**). We found that 75 of the 123 CpG elements assayed were differentially methylated in gastrocnemius muscle by the FNSS mutant relative to the control (Benjamini Hochberg corrected p-value < 0.05) (**Fig. 1D, Supplemental Table 1**). Interestingly, most of the differentially methylated CpGs within the intragenic CpG island were down-regulated whereas most of the differentially methylated residues within the gene (but outside of the CpG island) were up-regulated (**Figs. 1E-F**). Amplicons targeted to homologous regions of the *mDec2* gene revealed no changes in CpG DNA methylation of mice harboring the FNSS mutant BAC transgenes relative to the control BAC transgenes, suggesting that the mutation affects DNA methylation *in cis* (**Supplemental Fig. 1E**). Altogether, these data show that the FNSS mutation alters the DNA-methylation landscape of *hDEC2* in muscle, inhibiting expression of the transcript.

### The FNSS mutation silences the DEC2 transcriptional program in Type IIb Myonuclei

As DEC2 is a transcription factor, we next sought to characterize the effect of the FNSS mutation on genome-wide transcription by performing single nucleus RNA-sequencing (snRNA-seq) from gastrocnemius muscle of control and FNSS mutant mice using the 10x Genomics single cell 3’ v4 platform. Following filtering by expression and features, removal of doublets and empty cells, RPCA clustering with 0.4 resolution, and semi-automated annotation using Seurat::FindAllMarkers and a reference dataset (11), we detected 15,379 genes across 49,120 nuclei in 27 clusters representing 17 cell types (**Fig. 2A**). The largest cell-type comprised 50% of nuclei and was annotated as Type IIb Myonuclei (*Prkag3*+, *Slc38a4*+, *Gdap1*+), while Type IIa Myonuclei (*Ankrd2*+, *Bdh1*+, *Gm12724*+), Fibro-Adiponergic Precursors (“FAPs”, *Dpep1*+, *Col6a6*+, *Rtl4*+), and Endothelial cells (*Dach1*+, *Myct1*+, *Sox17*+) each comprised ∼10% of detected nuclei, and all other cell-types were less than 4% of detected nuclei (**Supplemental Figs. 2A-B, Supplemental Table 2**). Seurat::FindAllMarkers did not identify any marker genes for cluster 23 (“Unknown”) when run relative to the 27 clusters identified by RPCA (**Supplemental Table 2)**, but was able to identify markers consistent with mature adipocytes (*Plin1*+, *Cidec*+, *Slc7a10*+) when run relative to the set of 17 final annotated cell-types (**Supplemental Fig. 2A**). All annotated cell types that constituted more than 1% of the total population were at similar proportions in FNSS mutant and control mice, suggesting that the FNSS mutation does not alter the cell-type composition of the muscle (**Supplemental Fig. 2B**). However, cells from cluster 23 that were unsuccessfully annotated relative to other clusters and likely to be mature adipocytes (“Unknown”), were higher in control gastrocnemius (average of 0.69% of all cells) relative to FNSS mutant (average of 0.12% of all cells) (**Supplemental Fig. 2B**).

**Figure 2:**
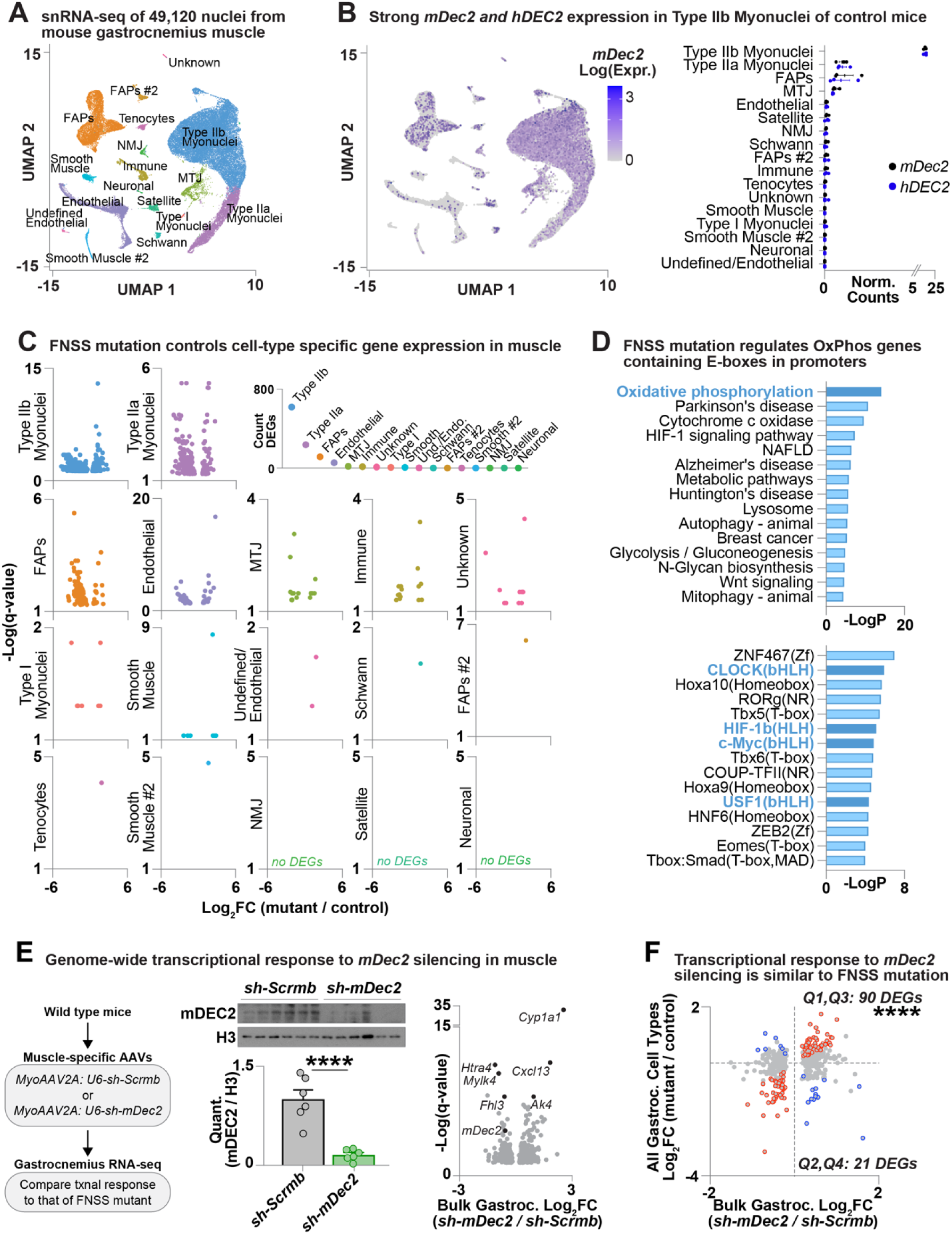
The FNSS mutation silences the DEC2 transcriptional program in Type IIb Myonuclei. **A)** Uniform manifold approximation and projection (UMAP) of reciprocal principal component analysis (RPCA) clustering of snRNA-seq data from control and FNSS mutant mouse gastrocnemius muscle that identified 17 cell types (as labeled) across 49,120 nuclei that passed filtering. n=3 mice/group. **B)** (*left*) UMAP of RPCA clustering of snRNA-seq data as above and with normalized *mDec2* expression in nuclei from control mice. (*right*) Pseudobulked expression of *mDec2* and *hDEC2* in each cell-type of control mice, normalized to average expression across all cell types and plotted by rank-order of *mDec2*. **C)** Volcano plots of differentially expressed genes (DESeq2 FDR-adjusted p-value < 0.05) from FNSS mutant relative to control for pseudobulked data from each cell-type. Ordered from *top-left to bottom-right* by number of differentially expressed genes within each cell-type. Summary of rank-ordered count of differentially expressed genes per cell-type in *top-right*. **D)** Gene ontology (*top*) and promoter motif (*bottom*) analysis of differentially expressed genes by FNSS mutant relative to control in Type IIb Myonuclei with representative groups highlighted in blue. **E)** (*left*) Experimental model depicting use of *MyoAAV2A: U6-sh-Scrmb* or *MyoAAV2A: U6-sh-mDec2* to achieve muscle-specific *mDec2* silencing. (*middle*) Western blotting for DEC2 and H3 in gastrocnemius muscle with quantification. Unpaired, two-way student’s t-test, n=6 mice/group. (*right*) RNA-sequencing in the same context with 480 genes differentially expressed (DESeq2 FDR-adjusted p-value < 0.05). n=3-6 mice/group. **F)** Comparison of transcriptional response to *mDec2* silencing (x-axis) to pseudobulked transcriptional response to FNSS mutant across all gastrocnemius cell types (y-axis) for those genes differentially expressed by *mDec2* silencing. Genes differentially expressed in both comparisons with the same direction of effect (red) or opposite direction of effect (blue) are highlighted and numbers summarized. Binomial test. **** p<0.0001. Data shown as mean +/- SEM. See also Supplemental Tables 2-4 and Supplemental Figure 2.

Interestingly, *mDec2* was significantly enriched in Type IIb Myonuclei relative to all other detected cell types in control mice, suggesting that *mDec2* is a marker of Type IIb Myonuclei (**Supplemental Table 2**). Indeed, assessing pseudobulked expression of *mDec2* and *hDEC2* across all muscle cell types revealed ∼20x more expression of *mDec2* in Type IIb Myonuclei relative to all other cell types with low expression in nuclei annotated to Type IIa Myonuclei, FAPs, and myotendinous junction (MTJ), and minimal expression in all other cell types (**Fig. 2B**). We found that *mDec2* and *hDEC2* had similar expression patterns across muscle cell types (**Fig. 2B**) indicating a strong fidelity in expression patterns from regulatory elements contained within the BAC transgene. In line with qPCR experiments showing silencing of full-length *hDEC2* in FNSS mutant mice, pseudobulked reads that span the final two splice junctions (which are found in the main *hDEC2* isoform (201)), were decreased in FNSS mutant mice relative to controls (**Supplemental Fig. 2C**). Also consistent with a role for intragenic CpG island methylation in regulating splicing through transcriptional interference (7, 8), pseudobulked reads that span the first and second splice junctions, which are found in both the full-length coding (201) and truncated non-coding (203) *hDEC2* isoforms, were unaffected by the FNSS mutation (**Supplemental Fig. 2C**).

To determine the effect of the FNSS mutation on genome-wide gene expression programs in each cell type, we performed differential gene expression analysis of pseudobulked snRNA-seq data for each cell type using DESeq2. The FNSS mutation caused differential expression (“DE”, DESeq2 FDR-adjusted p-value<0.05) of 619 genes in Type IIb Myonuclei, 237 genes in Type IIa Myonuclei, and 114 genes in FAPs, consistent with basal expression patterns of *mDec2* and *hDec2* across cell types (**Fig. 2C, Supplemental Table 3**). Genes that were DE by the FNSS mutation in Type IIb Myonuclei enriched in gene ontology terms associated with oxidative phosphorylation (**Fig. 2D, Supplemental Table 4**). Representative of the general phenotype on oxidative phosphorylation genes, *Ndufb9*, a nuclear-encoded electron transport chain component, was down-regulated in Type IIb Myonuclei of FNSS mutant mice relative to control (**Supplemental Fig. 2D**). Promoter motif analysis of DE genes from Type IIb Myonuclei revealed enrichment of E-box motifs bound by bHLH transcription factors such as DEC2, consistent with a direct role for DEC2 in regulating gene expression in this cell type (**Fig. 2D, Supplemental Table 4**).

Finally, we sought to understand whether the transcriptional changes from the FNSS mutant in muscle were consistent with those caused by decreased expression of *DEC2*. We packaged shRNAs against *mDec2* (or a scramble control) into AAVs that were designed and validated to specifically infect muscle cells after systemic injection (“MyoAAV2A”, (12)). Mice were injected retro-orbitally (3x10^11^ GC/mouse) and allowed to recover for 2 weeks before RNA-sequencing was performed from bulk gastrocnemius muscle to identify the transcriptional effect of *mDec2* silencing. Western blotting confirmed knockdown of *mDec2* in muscle and RNA-sequencing identified 480 genes (including *mDec2)* to be significantly DE (**Fig. 2E, Supplemental Table 3**). Gene ontology and regulatory element motif analysis of DE genes identified from RNA-sequencing of gastrocnemius muscle from *mDec2* knockdown mice revealed terms associated with oxidative phosphorylation and motifs associated with bHLH transcription factors (**Supplemental Fig. 2E, Supplemental Table 4**). This suggests a similar transcriptional response as we had observed in FNSS mutant Type IIb Myonuclei relative to controls. Interestingly, we also observed enrichment of DNA motifs associated with MADS-domain containing transcription factors, which have also been implicated in sleep control (13). Directly comparing the transcriptional response to *mDec2* knockdown in bulk gastrocnemius tissue with the transcriptional response to the FNSS mutant in pseudobulked snRNA-seq data across the entire gastrocnemius muscle, we found 111 genes to be DE in both conditions (shDec2 vs shScramble p-adj<0.05, FNSS mutant vs control p<0.05 in pseudobulked data from all cell types) (**Fig. 2F**). Comparing the direction of effect from *mDec2* knockdown and the FNSS mutant, we found that 90/111 of the DE genes were similarly affected by both interventions, suggesting that the FNSS mutant and *mDec2* knockdown have significantly concordant transcriptional responses (binomial test, p-value < 2.31 × 10^-11^) (**Fig. 2F**). Altogether, these data reveal that the FNSS mutant silences DEC2-mediated transcription in Type IIb Myonuclei in mouse gastrocnemius muscle, decreasing expression of transcripts associated with oxidative phosphorylation.

### Silencing of mDEC2 in muscle is sufficient to decrease sleep need

The FNSS mutation was identified in humans that require only 6.5 hours of sleep each night to awaken refreshed (1). Introducing the mutation in mice increased wakefulness during the light period, decreased NREM sleep during the light period, increased number of NREM and wake bouts, and decreased duration of NREM and wake bouts without affecting REM sleep (1). We found here that the FNSS mutation silences *DEC2* and drives a transcriptional response in muscle that is similar to that produced by muscle-specific viral knockdown of *mDec2* (**Figs. 1-2**). To understand the extent to which decreasing DEC2 in muscle is sufficient for reducing sleep duration, we characterized sleep features of mice with *mDec2* knocked down specifically in muscle using MyoAAV2A-U6-shRNAs as described above. Electroencephalogram (EEG)/electromyogram (EMG) were carried out both at baseline and in response to a 6-hour bout of gentle-touch sleep deprivation (**Fig. 3A**). Sleep/wake vigilance states were scored by the automated platform, SPINDLE, which has comparable performance to an expert human (14). Remarkably, *mDec2* knockdown in muscle increased wakefulness and decreased NREM sleep at baseline, supporting a role for muscle DEC2 in regulating sleep/wake homeostasis (**Fig. 3B**). Muscle *mDec2* knockdown increased wakefulness by 65 minutes and decreased NREM sleep by 75 minutes during the light period. Muscle *mDec2* knockdown also increased the number of wake and NREM bouts, while simultaneously decreasing the average duration of bouts, suggestive of increased sleep fragmentation (**Figs. 3C-D**). We observed no significant effect of *mDec2* knockdown on total REM sleep at baseline nor REM sleep bout number or duration, suggesting that *mDec2* knockdown primarily affects NREM sleep (**Figs. 3B and 3E**). This is consistent with prior observations in FNSS mutant mice (1). Interestingly, quantification of transitions between sleep vigilance states revealed that NREM bouts transitioned more frequently into wakefulness and less frequently into REM sleep in *mDec2* muscle-knockdown mice relative to control mice during the light period (**Fig. 3F**). Thus, decreasing DEC2 in the muscle is sufficient to recapitulate the basal sleep phenotypes of the FNSS mutation.

**Figure 3:**
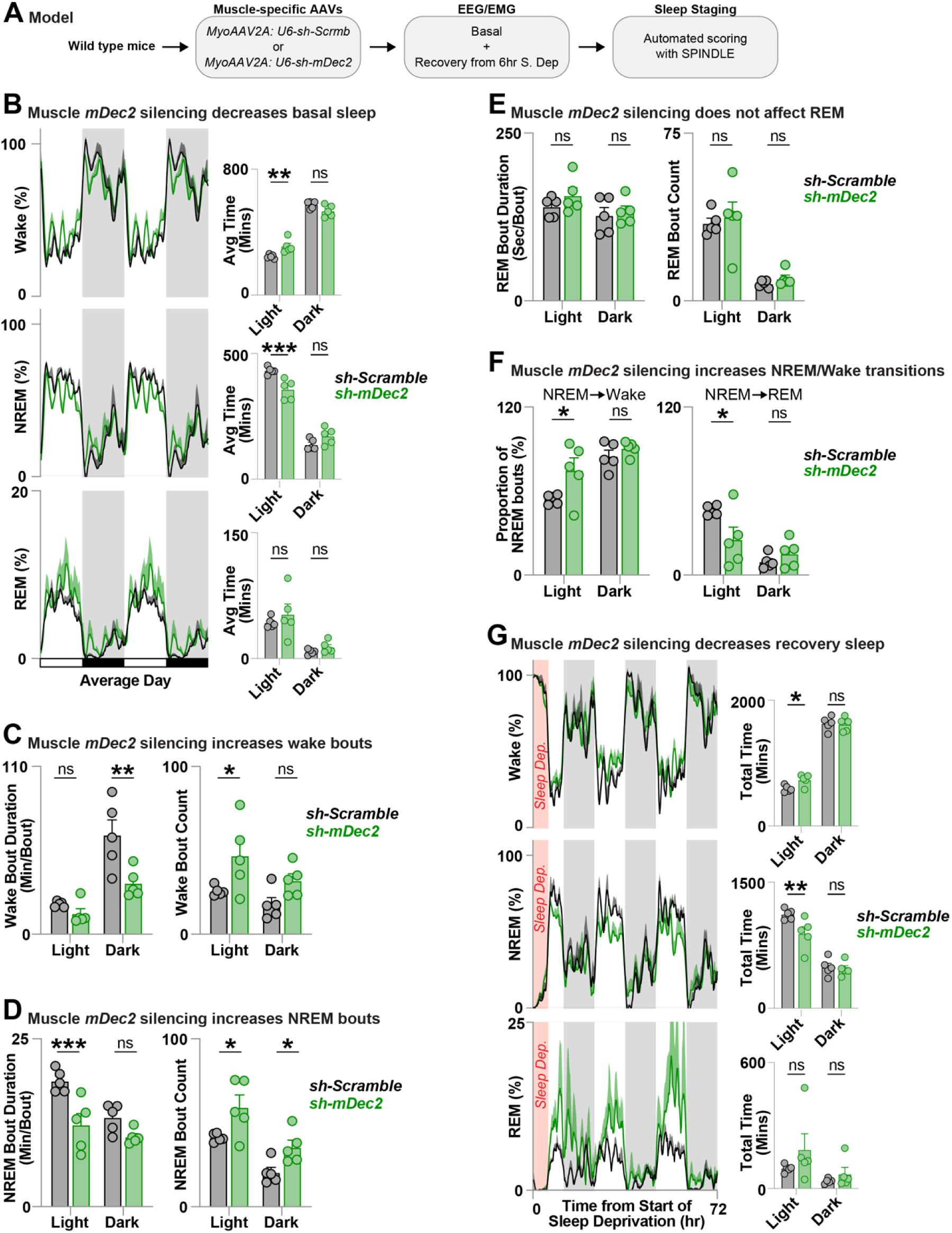
Silencing of *mDEC2* in muscle is sufficient to decrease sleep need. **A)** Experimental model depicting sleep quantification by EEG/EMG and scoring by SPINDLE in mice with muscle-specific *mDec2* silencing and controls. **B)** Percent of time spent in (*top*) wakefulness, (*middle*) NREM sleep, or (*bottom*) REM sleep by EEG/EMG for control (*sh-Scramble*, black) mice and those with muscle-specific *mDec2* silencing (*sh-mDec2*, green) across the average baseline day with quantification of time spent in each vigilance state and (*right*) quantified for the average light and dark periods. Double plotted for clarity. 2-way ANOVA with Fisher’s LSD tests, n=5 mice/group. **C-E)** (*left*) Average duration and (*right*) number of bouts of **(C)** wakefulness, **(D)** NREM sleep, and **(E)** REM sleep quantified from the average light and dark period across control mice and those with muscle-specific *mDec2*-silencing. 2-way ANOVA with Fisher’s LSD tests. **F)** Bout transition analysis depicting proportion of NREM bouts that transition to (*left*) wakefulness or (*right*) REM bouts during the average light and dark periods. 2-way ANOVA with Fisher’s LSD tests. **G)** Percent of time spent in (*top*) wakefulness, (*middle*) NREM sleep, and (*bottom*) REM sleep by EEG/EMG during and after 6-hours of gentle-touch sleep deprivation that began at the start of the light period. (*right*) Quantification of total time spent in each vigilance state while recovering from sleep deprivation during the light (6-12hr, 24-36hr, and 48-60hr) and dark (12-24hr, 36-48hr, and 60-72hr). 2-way ANOVA with Fisher’s LSD tests, n=5 mice/group. ns not significant, * p<0.05, ** p<0.005, *** p<0.001. Data shown as mean +/- SEM. See also Supplemental Figure 3.

Our data suggests that the FNSS mutation decreases sleep by affecting DNA methylation of a conserved intragenic CpG island in *hDEC2*, silencing the gene in muscle. However, the FNSS mutation also causes a change in the amino acid sequence of DEC2 (P384R), thus we wanted to specifically assess the extent to which the change in DEC2 protein sequence in muscle might affect sleep. To normalize expression level and assess possible effects from the change in the amino acid sequence in muscle, we used mouse lines in which the cDNA transgene for WT *hDEC2*, or FNSS mutant *hDEC2* was knocked into the H11 locus and expression was under control of the CAG promoter and a Cre-inducible LoxP-stop-LoxP element (2). We crossed these lines to a muscle-specific Cre line (*ACTA1-Cre*, JAX: 006149) to overexpress WT and FNSS mutant *hDEC2* at similar levels in the muscle (**Supplemental Fig. 3A**). We assessed sleep by quantifying rest/activity patterns by infrared-video analysis and observed no difference in rest/activity behavior between the two groups (**Supplemental Fig. 3B**). These data suggest that the FNSS mutation does not affect sleep by changing DEC2 amino acid sequence in muscle.

FNSS mutant mice demonstrate increased wakefulness (and decreased NREM sleep) at both baseline and following sleep deprivation, indicative of a role for the mutation in improving sleep functional efficiency (1). Thus, we sought to test whether the increased wakefulness and decreased NREM sleep that we observed in muscle-specific *mDec2* knockdown mice persisted after sleep deprivation. Control and muscle-specific *mDec2* knockdown mice were subjected to gentle-touch sleep deprivation for the first 6 hours of the light period, then allowed to recover for 66 hours while sleep was quantified by EEG/EMG. We observed increased wakefulness and decreased NREM sleep after sleep deprivation in mice that received MyoAAV2A-sh-*mDec2* viruses relative to *MyoAAV2A-sh-Scramble* viruses (**Fig. 3G**). These results suggest that decreasing DEC2 in muscle is sufficient to improve the functional efficiency of recovery sleep.

Overall, these data show that silencing of DEC2 in muscle is sufficient to decrease sleep duration, likely by improving sleep functional efficiency, thus recapitulating the phenotype of FNSS mutants.

### Concordant control of transcription and sleep by E-box binding TFs in the muscle

We found that DEC2 in muscle regulates sleep and controls expression of genes involved in oxidative phosphorylation and with E-boxes in their promoters. As DEC2 contains a bHLH protein domain, these results are consistent with a direct role for DEC2 in regulating transcription of these genes. However, the bHLH-containing transcription factor family contains over 100 members (including BMAL1, MyoD1, HIF1a and Myc) and bHLH domains require hetero- or homo-dimerization for DNA binding, suggesting the possibility that DEC2 in muscle may drive effects on transcription and sleep through interactions with other bHLH-containing transcription factors and/or competition for E-box binding. Intriguingly, the bHLH-PAS circadian transcriptional activator, BMAL1, has previously been shown to regulate sleep through muscle-specific mechanisms. NREM sleep, quantified by EEG/EMG, was increased in muscle-specific *Bmal1* knockout mice. Moreover, NREM was normalized with muscle-specific rescue of BMAL1 in the background of whole body *Bmal1* knockout (15). In a separate study, whole body *Bmal1* knockout decreased total wheel-running activity, a waking behavior, which was normalized in mice with muscle-specific BMAL1 rescue (16). These publications suggest that BMAL1 in muscle exerts an opposite effect on sleep relative to DEC2.

We sought to understand whether we could identify a sleep-associated transcriptional program in muscle by identifying the genes that are controlled by both DEC2 and BMAL1. We had identified 480 genes that were DE by RNA-seq in gastrocnemius muscle after *mDec2* silencing, 111 of which were also DE in pseudobulked snRNA-seq data from all gastrocnemius muscle cells of FNSS mutant mice (**Figs. 2E-F, 4A**). We leveraged public RNA-seq datasets from gastrocnemius of muscle-specific *Bmal1* knockout mice (17, 18) to find those genes expressed in muscle that were DE by all three of: *i) mDec2* knockdown; *ii)* the FNSS mutation; and *iii)* muscle-specific *Bmal1* knockout. We found 76 genes fit these criteria. We then determined the proportion of genes that were transcriptionally regulated by each intervention in a direction that was consistent with the reported sleep phenotype (i.e. those genes that are DE by FNSS mutant and *mDec2* knockdown in the same direction with each other and the opposite direction from muscle-specific *Bmal1* knockout). Of the 76 genes that were DE in each of the three interventions, 36 genes were DE in a pattern consistent with the effects of each intervention on sleep, representing a significant over-enrichment relative to the 19 genes expected by chance from this analysis (binomial test p<0.00003) (**Fig. 4A**) (**Supplemental Table 5**).

**Figure 4:**
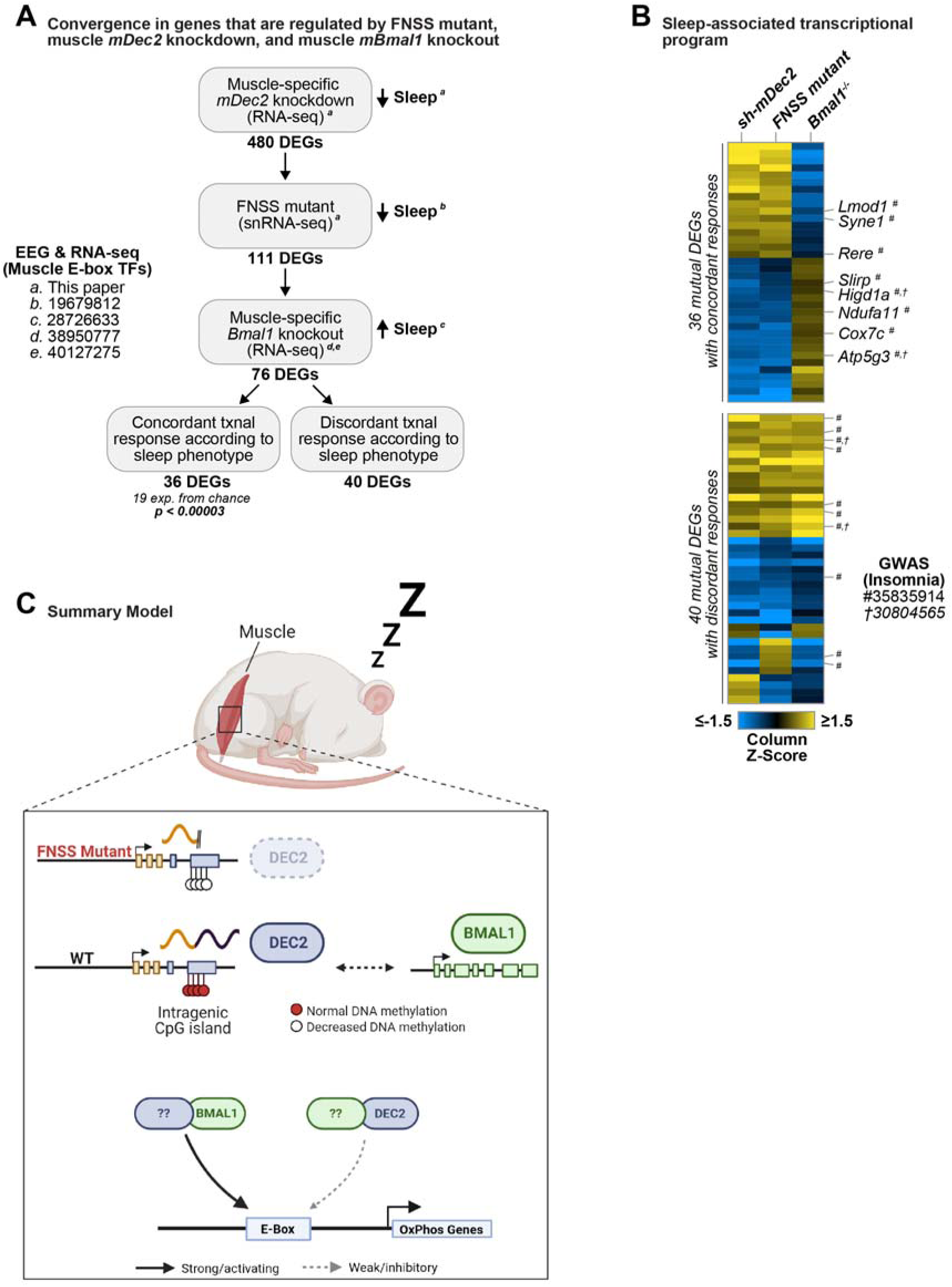
Concordant control of transcription and sleep by E-box binding TFs in the muscle. **A)** Schematic summarizing the number of genes that are differentially expressed in gastrocnemius muscle from each of muscle-specific *mDec2* knockdown (*See also Fig. 2E*), FNSS mutant (*See also Fig. 2F*), and muscle-specific *Bmal1* knockout. The effect of each intervention on sleep as measured by EEG/EMG (*See also Fig. 3*). 36/76 genes have transcriptional responses that are consistent with the effect of all three interventions on sleep, whereas 19 genes were expected by chance (binomial test with 3 independent variables, p-value as shown). PubMed ID numbers for published sources are shown. **B)** Heatmap depicting the effect of the interventions on the differentially expressed genes as above. Genes that were identified in either of the two genome-wide association studies for insomnia (PubMed ID numbers listed) are labeled. **C)** Summary model: The FNSS mutation silences production of full-length *hDEC2* in gastrocnemius muscle by decreasing methylation of a conserved intragenic CpG island. DEC2, BMAL1, and potentially other bHLH-containing transcription factors regulate sleep and expression of genes involved in oxidative phosphorylation and that have promoter E-box DNA motifs. The myokines that transmit sleep-associated transcriptional programs from the muscle to the brain to regulate sleep remain unknown. Model figure created using BioRender.com. See also Supplemental Table 5.

We next sought to refine the gene set that was regulated by DEC2 and BMAL1 to identify the portion of the transcriptional program that may be relevant to sleep in the general population of humans. To do this, we compared all genes that were differentially regulated by DEC2 and BMAL1 in the muscle to those genes that were annotated to polymorphisms that significantly associate with insomnia in either of two genome-wide association studies (GWAS) of more than 1 million individuals (19, 20). We identified 18 DEC2-, FNSS-, and BMAL1-DE genes that were associated with insomnia in the general public, 8 of which demonstrated transcriptional responses to DEC2 and BMAL1 interventions that were consistent with their effects on sleep (**Fig. 4B, Supplemental Table 5**). Suggesting an important role for oxidative metabolism in muscle in regulating sleep, three genes identified from this analysis were components of the electron transport chain: *Ndufa11* (Complex I); *Cox7c* (Complex IV); and *Atp5g3* (ATP Synthase), while an additional three genes encode proteins that regulate mitochondrial oxidative metabolism: *Rere* (a co-regulator of retinoic acid receptor (21)); *Slirp* (a mitochondrial mRNA-stabilizing protein (22)); and *Higd1a* (an assembly factor for complex IV (23, 24)). We also identified *Lmod1* (an actin filament nucleator (25)) and *Syne1* (a nuclear envelope scaffolding protein (26)) (**Supplemental Table 5**). Altogether, our data suggests that bHLH-transcription factors control expression of a transcriptional program in muscle that involves oxidative phosphorylation and regulates sleep.

## Discussion

We found that the FNSS mutation identified in humans with decreased sleep duration each day alters methylation of a conserved intragenic CpG island in the terminal exon of *hDEC2* to silence expression of the full-length gene in Type IIb Myonuclei in the muscle and dysregulate expression of genes involved in oxidative phosphorylation and controlled by bHLH-containing transcription factors (**Fig. 4C**). Muscle-specific knockdown of *mDec2* was sufficient to decrease sleep and recapitulate the transcriptional signature of the FNSS mutation in muscle. Finally, we compared sleep GWAS data with our muscle expression analysis results to identify 8 genes that putatively drive a muscle-dependent sleep phenotype, 6 of which are involved in oxidative metabolism.

We found that DEC2 is highly enriched in Type IIb Myonuclei in gastrocnemius muscle. The gastrocnemius contains predominantly ‘fast twitch’ fibers, including glycolytic Type IIb and oxidative-glycolytic Type IIa fibers, and relatively few ‘slow twitch, oxidative’ Type I fibers. We observed decreased expression of oxidative phosphorylation genes in Type IIb Myonuclei in conditions associated with improved sleep efficiency, suggesting that a transcriptional program that strengthens the metabolic identity of these fibers may be beneficial for sleep. Interestingly, a recent study in Type I flight muscles from *Drosophila melanogaster* identified increased oxidative respiration in cells expressing the FNSS mutant (4), suggesting that DEC2 may reinforce fiber identity in a muscle-specific manner. While our studies were focused on the FNSS mutation, exciting new work shows that exercise training affects intragenic DNA methylation and fiber-type switching, suggesting a similar mechanistic pathway may link exercise with sleep (27).

Our experiments focused on the gastrocnemius muscle, finding that *hDEC2* was silenced in that tissue in FNSS mutant mice and that knockdown of *mDec2* with muscle-specific AAVs (12) decreased sleep and improved recovery from sleep deprivation. However, we cannot rule out that the FNSS mutation also affects expression patterns in more heterogeneous tissues like the brain. Consistently, we previously found that expression of prepro-orexin (*Hcrt*) was increased in hypothalamus of FNSS mutant transgenic mice and that an orexin antagonist partly attenuated the FNSS phenotype (2). Prior studies with tissue-specific rescue of BMAL1 in the context of whole body *Bmal1* deletion reinforced dual contributions of brain and muscle to sleep and wakeful-activity patterns. Muscle-specific rescue of *Bmal1* restored normal levels of NREM sleep (EEG) and wakeful-activity (wheel-running) in whole body *Bmal1* knockout mice (15, 16). Conversely, brain-specific rescue of *Bmal1* restored normal circadian rhythms but did not rescue total wheel-running activity or sleep by EEG (15, 16). In support of a possible role for mis-expression of *hDEC2* in the brain in regulating sleep, a recent study forced expression of FNSS mutant *hDEC2* in different neuronal populations of *Drosophila melanogaster* and observed varied effects on healthspan and behavioral quiescence for longer than 5 minutes (sleep) relative to flies expressing WT *hDEC2* at a higher level (4). Exciting follow-up studies may interrogate whether reprogramming of *hDEC2* expression patterns across brain cell-types and/or brain regions alters the efficiency of sleep.

Oxidative metabolism in the brain has long been associated with sleep homeostasis (19, 28–30), yet our study has identified a role for this metabolic pathway in the muscle in regulating sleep. A remaining question is how oxidative phosphorylation within the muscle may signal to the brain, which proximally regulates sleep? It is conceivable that a metabolic byproduct or an energy-sensing pathway in Type IIb fibers may accumulate as a result of wakeful activity (walking, running, etc) and be secreted as a myokine that reduces sleep efficiency and elongates sleep bouts. Such a myokine may preferentially stimulate pathways within the hypothalamus that involve dual-regulation of sleep and energetic homeostasis. Such candidates include the orexin pathway (2), the AMPK/SIK3/HDAC pathway (31–33), and/or redox-gated voltage channels (34, 35). Exciting future work may leverage the excellent accessibility of human muscle to interrogate peripheral-central signaling mechanisms involved in sleep and/or generate therapeutic interventions that target DEC2-dependent transcriptional programs to improve sleep.

## Materials and Methods

### Mice

Mice were maintained in veterinarian-managed and IACUC-overseen vivarium at the University of California San Francisco, Rock Hall under 12:12 light:dark cycles and *ad libitum* access to PicoLabs 5053 chow. 3-6 month old male mice were used throughout. *hDEC2* BAC transgenic and *hDEC2* H11, Cre-dependent cDNA transgenic mice were previously generated by the Fu lab (1, 2) and backcrossed to C57B6/J mice purchased from Jackson labs. *ACTA1-Cre* mice used in muscle-specific controlled-expression experiments were purchased from Jackson Labs (strain 006149).

### RNA-seq

RNA was extracted from gastrocnemius muscle by mincing ∼100 mg in trizol, followed by gentle disruption by plastic pestle homogenization and total RNA extraction using spin columns (Zymo). Polyadenylated RNA was isolated, library preps performed, and paired-end 150bp sequencing was performed to ∼20M reads/sample (Novogene). Alignment of raw sequencing reads to mm10 was performed with STAR, reads annotated to gene features were counted with Subread::Featurecounts, differential expression analysis was performed with DESeq2, and gene ontology analysis of the KEGG database was performed with HOMER findGo.pl relative to background, as previously reported (36). Regulatory element motif analysis was performed with public gastrocnemius ATAC-Seq data from GEO (SRR8119870 & SRR8119871) (37) where peaks were identified by HOMER findPeaks.pl from nucleosome-free (<100bp) reads split with ATACseqQC. Motifs under NFR peaks that annotated to differentially expressed genes were identified with HOMER findMotifsGenome.pl with -size given and background of all NFR ATAC-seq peaks in the tissue. RNA-sequencing datasets from gastrocnemius muscle of muscle-specific *Bmal1* knockout (17, 18) were downloaded from GEO and processed as above.

### snRNA-seq

Whole mouse gastrocnemius muscle was submitted for snRNA-seq prep and sequencing with the 3’ v4 10xGenomics platform (Novogene) to ∼600M-700M raw reads per sample. snRNA-seq was processed through the pipeline detailed on www.NGS101.com. Briefly, fastq reads that passed QC were aligned to the GRC-m39 genome using CellRanger, empty droplets and doublets were removed with Seurat and scDblFinder, nuclei were filtered by features per nucleus (250-4000), UMI per nucleus (0-20000), and mitochondrial contamination (<10%). Mitochondrial, hemoglobin, ribosomal, and infrequently expressing genes (<0.1%) were filtered prior to integrated merging, expression normalization, and RPCA clustering with 0.4 resolution that was validated by condition separation and sample mixing score. Semi-automated annotation of 27 initial clusters using Seurat::FindAllMarkers and a reference dataset generated from mouse gastrocnemius (11) resulted in final annotation of 17 cell-types, one of which was unsuccessfully annotated. Analysis of cell-type proportions across conditions was performed by propeller testing. Cell-type specific differential expression was performed with cell-type specific pseudobulked data using Seurat and DESeq2. Gene ontology from the KEGG database and promoter motif analysis of known motifs were performed against background using HOMER findMotif.pl with options -start -300, -end 50. *hDEC2* expression was determined by aligning fastq reads to GRC-hg38 with CellRanger, filtering by nuclei used in GRC-m39 analyses above, pseudobulking all reads across all cell types for each sample, and counting splice junction-spanning reads per feature with Subread::FeatureCounts with options -J -M -O -p -g exon_id. Gastrocnemius bulk RNA-sequencing was compared with gastrocnemius snRNA-seq pseudobulked data from all cell-types.

### Bisulfite Sequencing PCR

Bisulfite sequencing PCR (BSP) was performed and analyzed by CDgenomics according to the primers listed below. Briefly, BSP primers were designed using the online MethPrimer software. Genomic DNA (1 ug) was converted using the ZYMO EZ DNA Methylation-Gold Kit (ZYMO) and one twentieth of the elution products were used as templates for PCR amplification. For each sample, BSP products of multiple genes were generated, pooled equally and subjected to adaptor ligation. Barcoded libraries from all samples were sequenced on the Illumina NovaseqX platform using paired-end 150 bp strategy. Adapters and low-quality reads were removed using Trimmomatic-0.36. Clean sequencing reads were aligned to the target sequences using Bsmap (v2.73) with default parameters. Methylation levels were defined as the fraction of read counts of ‘C’ in the total read counts of both ‘C’ and ‘T’ for each covered C site. On the basis of such read fractions, methylated cytosine was called using a binomial distribution as in the method described by Lister et al. (38) whereby a probability mass function is calculated for each methylation context (CpG, CHG, CHH). Only those CG covered by at least 200 reads in at least one sample were considered for testing.

### Muscle-specific *mDec2* knockdown

An shRNA targeting mouse *Dec2* (target sequence, 5′-CAAGTTACCGCACAGATTAAT-3′) and a scrambled control shRNA (5′-GCTACCGAGGACAGTGGACTG-3′) were assembled into the p-AAV-sh[control] backbone (Addgene plasmid #75438; RRID:Addgene 75438) using NEBuilder DNA assembly reagents (New England Biolabs) (39). Expression of shRNA and EGFP was driven by the U6 and CMV promoters, respectively. Recombinant AAV vectors were packaged using the MyoAAV2A (Myo2A) capsid as previously described (12). Briefly, HEK293 cells were co-transfected with the shRNA transfer plasmid, the MyoAAV2A Rep/Cap plasmid, and a helper plasmid. Viral particles were recovered by freeze-thaw lysis and purified by OptiPrep (iodixanol) density-gradient ultracentrifugation. Purified vectors were administered by retro-orbital intravenous injection at a dose of 3 × 10^11^ genome copies (GC) per mouse in a total volume of 100 µL. Experiments were performed 3 weeks after viral administration.

### EEG/EMG (basal and sleep deprivation)

EEG/EMG implantation and recording were performed as previously described (40). Under 2% isoflurane anesthesia, EEG screws were implanted over frontal (AP +1.25 mm, ML ±1.0 mm) and parietal (AP -3.0 mm, ML ±2.5 mm) cortices relative to bregma, and EMG leads were inserted into neck muscles. Following 3 weeks of postoperative recovery and 4 days of habituation to recording cables, freely moving, singly housed mice were recorded at 400 Hz using Sirenia software (Pinnacle Technology). Wakefulness, non-rapid eye movement (NREM) sleep, and rapid eye movement (REM) sleep were classified automatically in 4-s epochs using the SPINDLE-based algorithm provided through the sleepyRat web platform (41). Baseline measures were averaged over 2 consecutive days. Sleep deprivation was performed for 6 hours starting at lights on (ZT0) using gentle handling and light cage tapping during continuous cage monitoring by a trained lab member as previously described (42). When a mouse was visibly awake and moving, the outer rim of the cage was lightly tapped with the pipette. When a mouse became less active or stopped moving, it was gently touched/nudged the mouse with the pipette to keep it awake. Sleep was recorded by EEG/EMG during deprivation and for the 66 subsequent hours.

### Video-based activity monitoring

Video footage from singly-housed mice was recorded with infrared cameras and time spent mobile quantified with ANYmaze software as previously (43). Basal activity is determined by averaging four days of recording for each mouse.

### qPCR and Western blotting

qPCR analysis was performed from tissues that had been flash frozen in liquid nitrogen, cut into 25-50 mg pieces on dry ice, extracted with trizol by mincing and/or disruption with plastic pestle homogenization, debris removed by centrifugation, RNA purified by spin columns (Zymo), and reverse transcriptase performed before qPCR analysis with SYBR. The primers listed below were designed with NCBI primer design tool and specific to the full-length form of *mDec2* or *hDEC2*. To test differences in tissue-distribution across mouse lines, data was normalized to cerebellum and 2-way ANOVA with post-hoc Sidak-corrected multiple t-testing was performed between *mDec2* in control mice and *hDEC2* in FNSS mutant mice and compared to those tissues where *hDEC2* in control mice was also statistically different from *mDec2* in control mice. Western blotting was performed with anti-DEC2 antibody (R&D AF5226) from whole cell extracts of gastrocnemius tissue that had been minced and plastic-pestle homogenized in RIPA buffer containing 1%SDS and phosphorylase and protease inhibitors.

## PCR and BSP primers

### Description - Assay - F Primer - R Primer

hDEC2_Intragenic - BSP - GAGTAAAATAGGAATTTYGAATGTATATATAATATTTG - CTACTCAAAAAAATCCCTCRCAACCAAA
hDEC2_Intragenic - BSP - GATAATATYGAGGATAGGTAGGGGAA - RACCCCCTTCTACCTACCCTTCTACT
hDEC2_Intragenic - BSP - GGYGAGTTTTTTTYGGGAGGTTTTTGTTTGA - CRAAACAAAAACTAAAACCCCTCRCCTACTAC
hDEC2_Intragenic - BSP - TTTAATTTGTTTGTGGAAYGTTTTTTAAAATAGGT - CTATTCTATAACTAAACTAAATAAACCCC
hDEC2_Intragenic - BSP - GGATTTGTTGAGTTAATAGTTGYGGGGTGGG - CACCCCCATCCCTTCCTCATCCTAAA
hDEC2_Intragenic - BSP - TTAYGTTAAAATATTTGTTTATTAYGTGGGTTTTG - AACATCCTAAAAACTTTCAACAAAACTC
hDEC2_Intragenic - BSP - TYGTTTTAATGAAGGGAAAGTATAAGTAATTTAAT - CTTAAAATTAACTTTAAAACACTTAAAAACTTTAACC
hDEC2_Promoter - BSP - GGYGGGGATATTTGATTAGGGTTATYGGAAAGGA - TTCTATAATTCAAACCAACAACACAATC
hDEC2_Promoter - BSP - GGYGTTTTTGGGTTAATTAAATTTTTTYGTAGTAGT - TCTCCCTTCCCAACCCCCACTCAACC
hDEC2_Promoter - BSP - AGGGGTTATTATAGAAAAGTTATGTAGT - CCCTATACTAATACCCRTTTAAAACC
hDEC2_Promoter - BSP - GGYGTYGGGAATTATAGGTTAGTAAG - CATACCTTCCCCTAAACTAACAAAAC
mDec2_Intragenic - BSP - GTATTTTTTTGAGAGTTTTTYGGGTTTATAG - TACTACCRCCRCTTTCCCTTACTTAT
mDec2_Intragenic - BSP - TATATTTYGGAGTTTATTAGGAGAATGAAAATG - CCAATAAATAAATAAATATTTAACTCACTACTATATC
mDec2_Intragenic - BSP - AAAGGTAAGGAGAGTAATAGAAGATAATTATTTATTAG - CTTCCAAAACAAAACAAAAAACTCCC
mDec2_Intragenic - BSP - GTYGYGGGGTATAGATATTTGTTTAG - CTACCRCRCCCTTCTACCTACCCTTC
mDec2_Intragenic - BSP - GAGTGGAAYGTATTTAAGTYGGTTTGGA - CACCTCTTCAATTAAATTTTTCAACCAA
mDec2_Intragenic - BSP - GYGGGAAGTTTTTGGGATGTTTTGGG - CCTTAACTAAACAACAACATCAAAAAATAATTAC
mDec2_Promoter - BSP - AGATTTTGGGGGGATGTGTGYGTTTTTAG - CCCTATAACCAAACACTACCCRAAATAAAAAC
mDec2_Promoter - BSP - AATAGAAATTAGTATTAGGTTTTTATTTYGGGAGGGG - CAAATTACAAAACAAAAACCTCCAAATC
mDec2_Promoter - BSP - TTTTTATTAATTGTTGTTGGTTTGGGTTAG - CCTAACCTAAAAAATATCTTTCTACCC
mDec2_Promoter - BSP - TTGAAAAGGGGGTGATTTGTAATTTG - CATCTACCTCTATATAATTAATATCACC
mDec2_Promoter - BSP - TATAGGGTAGGAGGTAYGTAAGGATT - TTACCRACCCTATACTAATACCCRCTAAAAAC
mDec2_Promoter - BSP - TAAGTTAAATAAGAATTTGAATTTTATTTTYGTGGGTAG - CRTACATTTAAAACCCAAATTCCTTCTC
hDEC2_exon3/4 - qPCR - ACATCTGAAATTGACAACTCTGGG - GCTCGGTTAAGGCGGTTAAA mDec2_exon4/5 - qPCR - ACAACACTGGGGCATTTGGA - CAGAGAGCGCTCCCCATTC
mActb - qPCR - CACTGTCGAGTCGCGTCC - TCATCCATGGCGAACTGGTG

## Statistical analysis

Statistical tests are stated throughout results and figure legends. Results were considered significant when p<0.05, unless otherwise stated. Data is represented as mean +/- SEM with biological replicates shown in quantifications and stated in legends.

## Data deposition

Raw and processed snRNA-seq, RNA-seq, and bisulfite-sequencing PCR data are deposited in the GEO repository under accession number GSE356205.

## Acknowledgements

The authors want to acknowledge C.B.P. and all members of the Fu and Ptacek laboratories for helpful discussions. This work was supported by the National Institute of Neurological Disorders and Stroke (grant R01NS117929 to L.J.P. and grants R35NS132160 and R01NS104782 to Y.-H.F.); the National Heart, Lung, and Blood, Institute (grant K99HL177253 to D.C.L.); the American Federation for Aging Research (grant A147272 to D.C.L.); and the Sandler Program for Breakthrough Biomedical Research, which is partially funded by the Sandler Foundation (Y.-H.F.). This research was conducted while D.C.L. was a Glenn Foundation for Medical Research Postdoctoral Fellow.

## Author Contributions

The design, execution, analysis, and visualization of experiments were done by D.C.L. with assistance from M.M. and V.V.A. in viral prep and EEG/EMG, J.M.W. in video-based activity, and Y-H.F. and L.J.P. in data interpretation. Y-H.F. supervised the project. D.C.L. wrote the manuscript. Y.-H.F., L.J.P., and M.M. edited the manuscript.

## Classification

Biological Sciences: Physiology

