## Supplementary Information for "Silencing of the DEC2 Transcriptional Program in Muscle Decreases Sleep Need"

**Email:**  ljp@ucsf.edu (L.J.P.); ying-hui.fu@ucsf.edu (Y.-H.F.)

**This PDF file includes:**

Figures S1 to S3

**Other supporting materials for this manuscript include the following:**

Tables S1-5

Figures

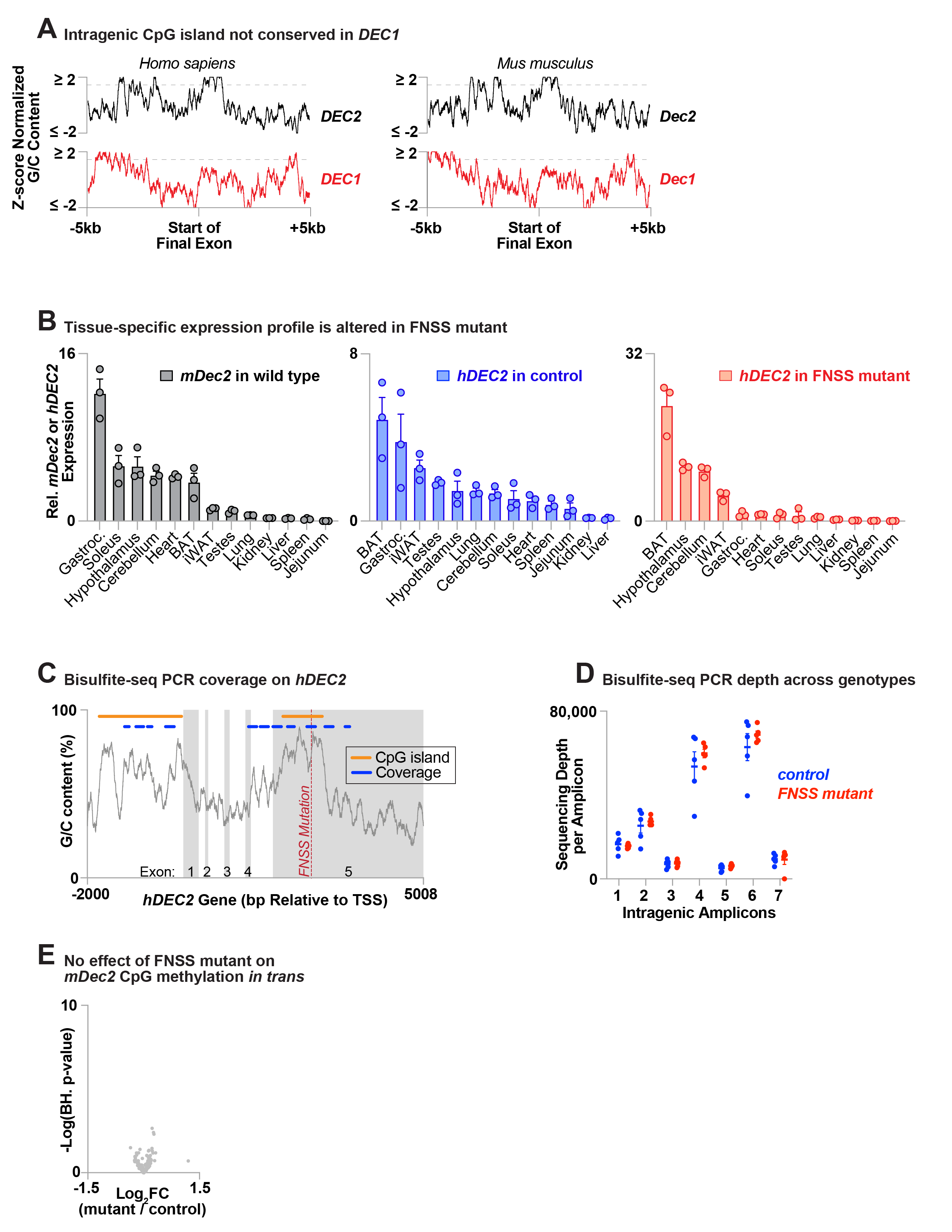

**Figure S1 (Related to Figure 1): A)** Z-score transformed, 100-nt rolling average of G/C content for *hDEC2, hDEC1*, *mDec2*, and *mDec1* centered on the start of the final exon. Horizontal line in each plot is at Z=1.75. **B)** Relative expression of (*left*) *mDec2* in wild type, (*middle*) *hDEC2* in control, and (*right*) *hDEC2* in FNSS mutant mice across 13 tissues. Data is relative to the mean signal across all tissues and each tissue is rank-ordered by mean expression in each probe. n=3 mice/group. **C)** Plot depicting the locations of each of 11 PCR amplicons used for Bisulfite-PCR with deep sequencing (“Coverage”, blue lines) relative to CpG islands (orange), transcription start site (TSS), and labeled features of the *hDEC2* gene. **D)** Sequencing depth of each control and FNSS mutant library across each of the 7 amplicons that cover intragenic CpG DNA elements in *hDEC2*. n=5 mice/group. **E)** Volcano plot depicting no CpG DNA methylation sites in *mDec2* showed significant differences in abundance in FNSS mutant mice relative to control mice. A total of 124 sites were covered in the assay, and no difference (gray) was found. Benjamini-Hochberg corrected multiple t-testing.

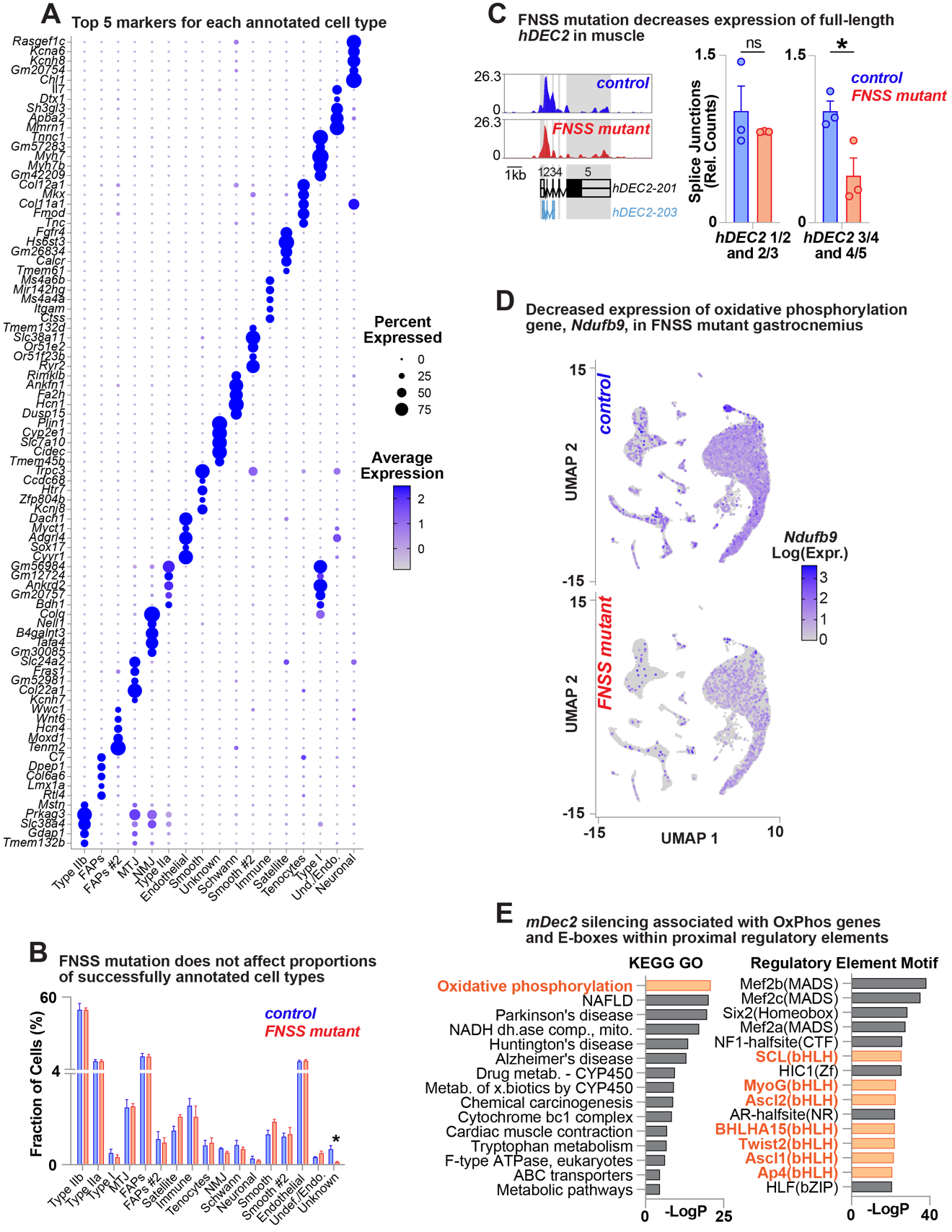

**Figure S2 (Related to Figure 2): A)** Bubble plot depicting the top 5 marker genes (y-axis) for each of 17 cell-types found in snRNA-seq analysis of control gastrocnemius muscle (x-axis) with average expression (color) and percent of nuclei (size of bubble) shown for each cell-type. **B)** Proportion of nuclei in each control and FNSS mutant gastrocnemius sample that annotate to each of 17 cell types. Propeller proportion test, n=3 mice/group. **C)** (*left*) RNA read pileup and (*right*) splice junction analysis of the *hDEC2* gene from pseudobulked snRNA-seq data from all cell types aligned to the GRC-h38 human genome for control and FNSS mutant mice. **D)** UMAP RPCA clustering of (*top*) control and (*bottom*) FNSS mutant snRNA-seq data with normalized expression of *Ndufb9* shown. **E)** (*left*) Gene ontology analysis of the KEGG database and (right) motif analysis of nucleosome-free regions that annotate to genes differentially expressed by muscle-specific *mDec2* silencing. Representative terms are highlighted.

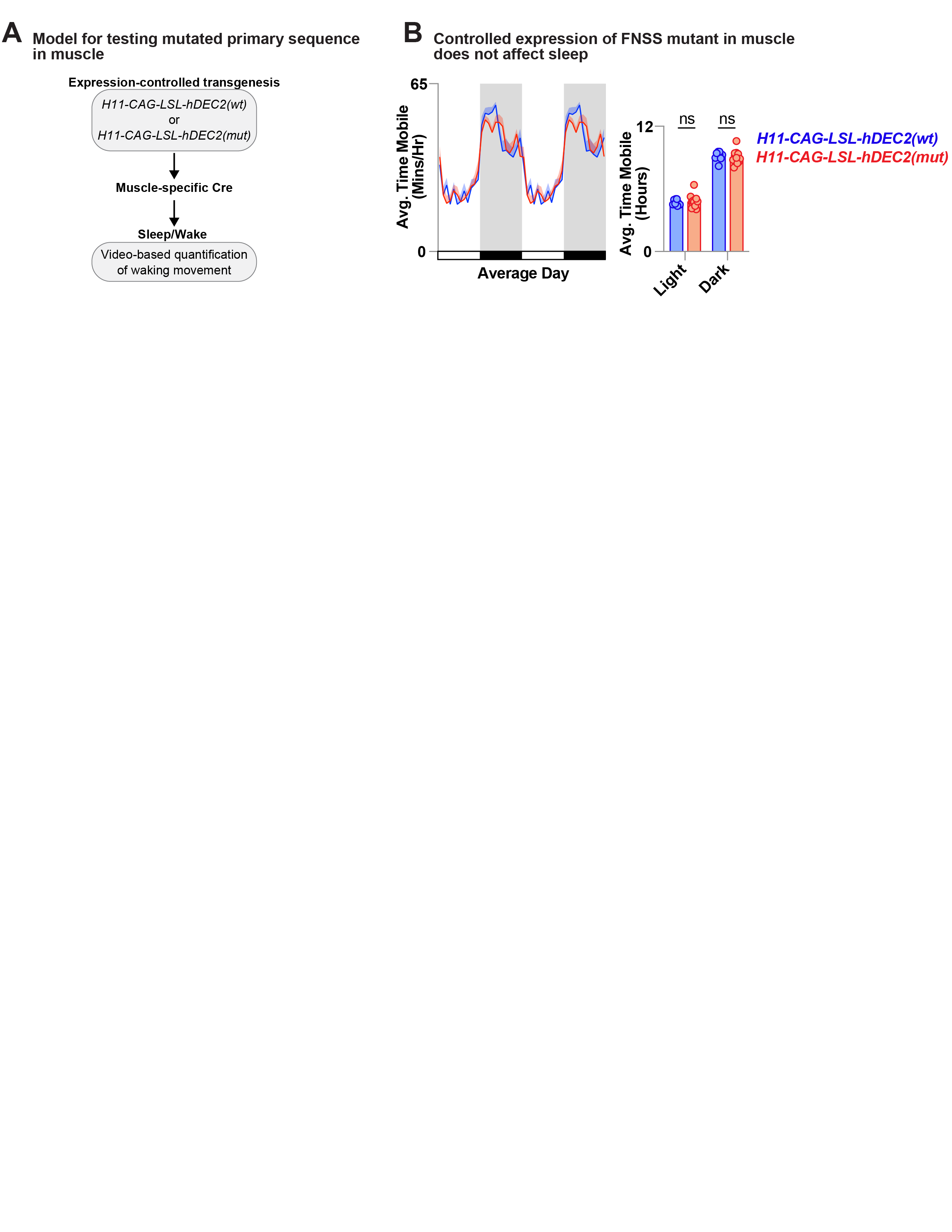

**Figure S3 (Related to Figure 3):** **A)** Experimental model depicting Cre-dependent cDNA transgenic mouse lines to normalize expression levels of WT and FNSS mutant *hDEC2* in muscle and test effects of change in amino acid sequence on waking movement. **B)** Time spent moving in the average day for control (blue) and FNSS mutant (red) expression-controlled, muscle-specific, transgenic mice with quantification in light and dark periods. 2-way ANOVA with Fisher’s LSD test, n=9-13 mice/group. Ns, not significant.

**Table S1 –** CpG bisulfite-PCR deep-sequencing analysis

**Table S2 –** Marker genes from snRNA-seq clusters

**Table S3 –** Differential expression analysis

**Table S4 –** GO & promoter motif analysis

**Table S5 –** Sleep-associated transcriptional program
